# Reactive Oxygen Species control cell fate decisions in intestinal stem cells

**DOI:** 10.64898/2026.12.30.777469

**Authors:** Silvia Torchio, Athanasia Stamelou, Mathilde Huyghe, Calvin Rodrigues, Jessica Truong, Silvia Fre

**Affiliations:** Institut Curie, Laboratory of Genetics and Developmental Biology, INSERM U934, CNRS UMR3215, PSL University, Sorbonne University, Paris, France

## Abstract

Intestinal stem cells must constantly balance self-renewal with differentiation, due to the high cell turnover in the tissue. Although genetic, epigenetic, and mechanical cues controlling stem cell decisions are well studied, the contribution of biochemical signals such as redox signaling remains less clear. We asked how reactive oxygen species (ROS) are distributed across the mouse small intestinal epithelium and whether they can influence cell fate. In mouse intestinal organoids, stem cells presented considerably higher ROS levels than differentiated cells. Freshly isolated intestinal crypts also showed a stronger ROS signal than villi *in vivo*. This difference is crucial to maintain a balanced cell type composition, as altering ROS levels in organoids shifted the balance between self-renewal and differentiation choices. Interestingly, increasing ROS also prompted differentiated Paneth cells to re-enter the cell cycle. Furthermore, a transient rise in ROS was crucial to promote the maturation of fetal intestinal organoids and the emergence of an adult-like stem cell pool *in vitro*. These findings identify redox signaling as a regulator of cell fate in organoid models of mouse small intestinal development and adult homeostasis.

## INTRODUCTION

In most somatic tissues, adult stem cells sustain long-term tissue turnover and contribute to replacing damaged cells after injury. To fulfill such an essential role, they must finely tune the choice between self-renewal and differentiation at each cell division. This balance is particularly critical in tissues where stem cells continuously divide throughout adult life, such as the skin or the intestine, demanding continuous cell production (Blanpain & Fuchs, 2014).

The intestinal epithelium is a paradigm of adult multipotent stem cells that need to sustain continuous tissue renewal. Dividing cells are confined to the crypts of Lieberkühn, epithelial invaginations into the underlying connective tissue. In the small intestine, the progeny of these dividing cells migrates apically onto the surface of the villi, finger-like protrusions into the gut lumen, where no further division occurs and all cells are terminally differentiated. The gut renewal process operates continuously, with cells taking four to five days to make the journey from the crypts to the villus tip (Sancho *et al*, 2003). The differentiated cells generated in this process are of five distinct types: absorptive, goblet, enteroendocrine, tuft and Paneth. Absorptive cells, also known as columnar cells or enterocytes (ECs), constitute the main cellular component of the villus (Noah *et al*, 2011); the other four classes are all secretory. Secretory cells comprise Paneth cells, which remain in the crypt and contribute to creating the stem cell niche.

The mechanisms controlling intestinal stem cell fate acquisition at the level of signaling pathways, metabolic, epigenetic and mechanical cues have been extensively studied (Takahashi & Shiraishi, 2020; Kuuluvainen *et al*, 2026; Schwayer *et al*, 2026; Zinner *et al*, 2020), both *in vivo* and in organoids, the latter allowing the investigation of epithelial-intrinsic properties without the interference of surrounding non-epithelial cells (Sato *et al*, 2009).

However, how biochemical cues such as reactive oxygen species (ROS), particularly H_2_O_2_, regulate the balance between stem cell proliferation and differentiation remains poorly understood. While ROS are known for promoting tissue regeneration in non-mammalian vertebrates (Love *et al*, 2013; Gauron *et al*, 2013; Ferreira *et al*, 2018; Carbonell-M *et al*, 2022), with limited examples from mammals (Bai *et al*, 2023), their implication as second messengers in adult tissue homeostasis or during development is less clear.

In tissues where resident stem cells rarely divide, such as the hematopoietic system or muscle satellite cells, ROS concentration is kept low to preserve genome integrity (Norddahl *et al*, 2011; Lian *et al*, 2022). However, in some instances ROS have been reported to act as second messengers to sustain proliferating cells, with redox variations skewing the self-renewal/differentiation balance; this is the case for mouse proliferative, self-renewing multipotent neural progenitors (Le Belle *et al*, 2011) and Zebrafish retinal progenitors (Albadri *et al*, 2019). Notwithstanding this intriguing observation, there is only a handful of studies that sought to clarify the redox signals triggered by ROS in stem cells (Lennicke & Cochemé, 2021).

To test the hypothesis that ROS levels might represent an additional level of control for cell fate decisions, we investigated the functional role of ROS in intestinal stem cells, both in adult homeostasis and during the transition from fetal progenitors to adult stem cells.

## RESULTS

### Intestinal stem cells display high ROS levels both *in vitro* and *in vivo*

It is well established that intestinal organoids recapitulate the cell diversity and spatial compartmentalization of the *in vivo* small intestine, keeping a clear physical separation between crypt domains, where proliferative (EdU+) and Paneth cells (*Ulex Europeus Agglutinin* or UEA+) reside, and villus domains, composed of terminally differentiated, non-dividing cells, predominantly represented by Keratin 20+ ECs (**Fig. 1A**). We determined ROS levels in mouse intestinal organoids and found them significantly higher in crypts than in the villus domains, as quantified by CellRox, a fluorogenic probe for the detection of ROS in live cells (**Fig. 1B-C**). Of note, we observed autofluorescence in the lumen space, even in the absence of CellRox (**Fig. S1A**); the lumen was therefore excluded from further analyses.

**Figure 1.**
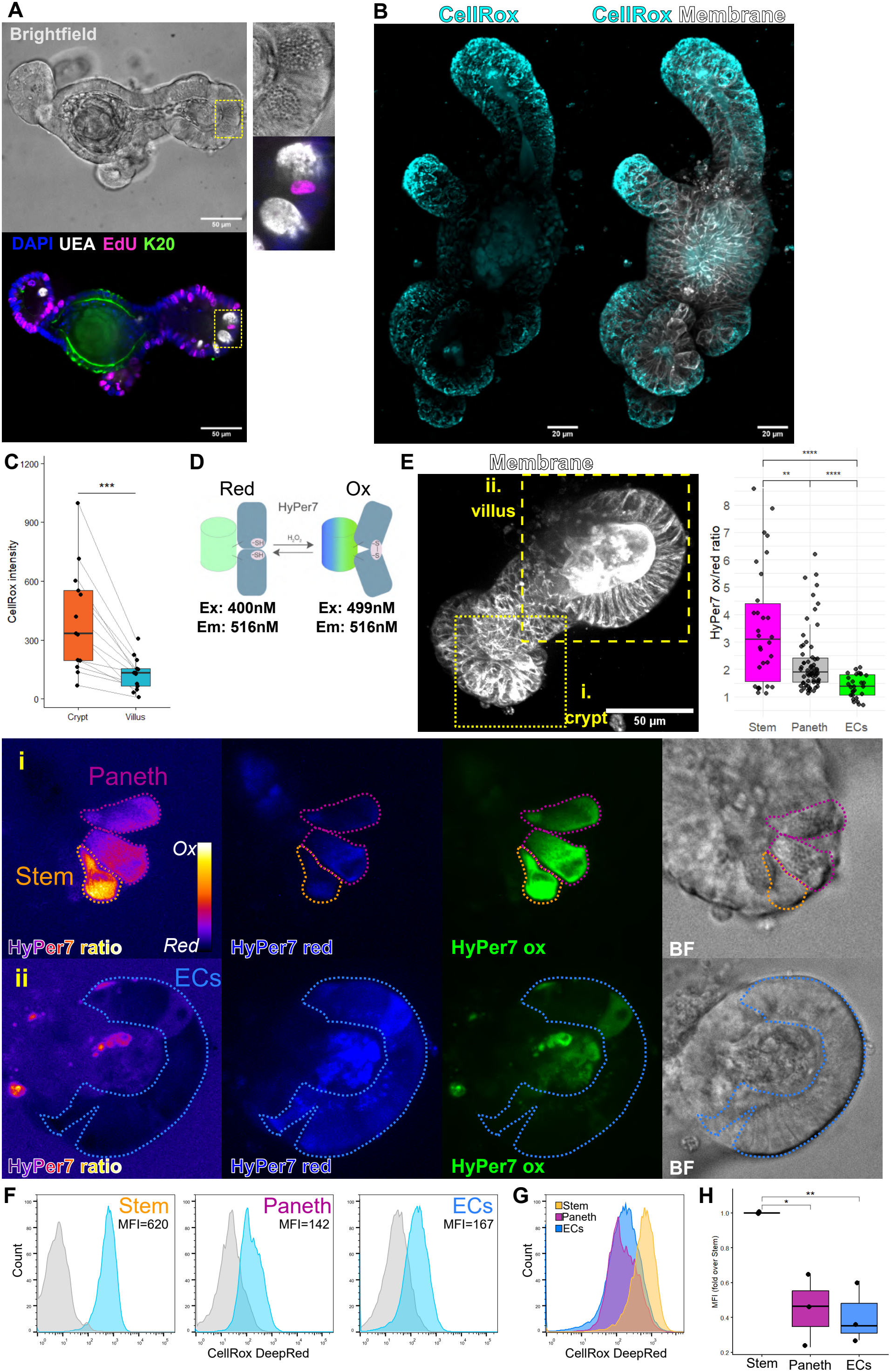
Intestinal stem cells have a higher concentration of ROS than differentiated lineages *in vitro.* **A.** Brightfield (top) and immunofluorescent staining (bottom) for the indicated cell identity markers in organoids. DAPI=nuclei, K20=ECs, UEA=Paneth cells, EdU=proliferative cells. The insert from the yellow rectangle shows correspondence between granule-dense cells by transmitted light and the Paneth marker UEA. **B.** Representative live imaging of CellRox staining (cyan) and membrane Tomato marker (white) in adult small intestinal organoids; Z-projection of the whole organoid. **C.** Quantification of CellRox intensity as paired measurements for crypt and villus portions within the same organoid. Paired t-test, *** p-value<0.001. **D.** Recapitulative scheme of HyPer7 principle and optical properties, adapted from Pak *et al*, 2020. Red=reduced HyPer7, Ox=oxidized HyPer7. **E.** Representative live imaging of organoids infected with the HyPer7 construct, showing membrane Tomato marker (white), ox/red ratio (fire LUT), the separate channels from the reduced (blue) and oxidized (green) form, and brightfield (BF). i=crypt region magnification, ii=villus region magnification. Single cell types are scored for identity and outlined by a dotted line, and the average HyPer7 ox/red ratio per cell type is shown. Anova with post-hoc Tukey correction; ** p-value<0.01, **** <0.0001. **F.** Flow cytometry histograms of the mean fluorescent intensity (MFI) of CellRox in stem cells, Paneth cells and ECs (in cyan) compared to the unstained (in grey) from one representative replicate. **G.** Flow cytometry overlay of the mean fluorescent intensity (MFI) of CellRox comparing stem cells (yellow), Paneth cells (purple) and ECs (blue) from one representative replicate. **H.** Average of N=3 experiments as in F, with MFI expressed as a fold over the Stem value of each replicate. Anova with post-hoc Tukey correction; * p-value<0.05, ** <0.01.

As organoid crypts contain two cell types, we then assessed if the stem cells or the Paneth cells drove the heterogeneous distribution of CellRox, using the more sensitive HyPer7 sensor (Pak *et al*, 2020). HyPer7 is a ratiometric, genetically encoded redox sensor that allows H_2_O_2_ quantification at single cell resolution, through a shift in the cpYFP excitation peak due to thiol oxidation status (**Fig. 1D**). In HyPer7 infected organoids, we confirmed that stem cells, identified based on their typical wedge-shape morphology, present the highest level of H_2_O_2_ (**Fig. 1E**). We also measured a significant difference between the H_2_O_2_ concentration in Paneth cells and in ECs, which present the lowest H_2_O_2_ levels (**Fig. 1E**); indeed, the low activation threshold of only 30nM H_2_O_2_ (Pak *et al*, 2020) enables HyPer7 to detect differences in ROS levels within the physiological range of living cells, that would remain undetectable with most available sensors (Sies & Jones, 2020).

We then assessed ROS levels in fate-biased organoids, enriched in stem cells, in Paneth cells, or in ECs (**Fig. S1B-C**), by culturing them in specific media (Yin *et al*, 2014). To further improve and accelerate ECs differentiation efficiency, we optimized a protocol combining Wnt suppression with Notch induction (IV medium in the absence of R-Spondin) (Yin *et al*, 2014; Farin *et al*, 2016), which efficiently blocked proliferation within 2d of culture (**Fig. S1D**). The use of fate-biased organoids corroborated the observation that ROS concentration is higher in stem cell-enriched organoids compared to ECs and Paneth differentiation conditions (**Fig. S1E**).

To further quantify ROS levels, we FACS-sorted organoid-derived cells based on CD24 and CD44 expression (Wang *et al*, 2013; Habowski *et al*, 2020); stem cells are CD44^high^/CD24^med^, Paneth cells are CD24^high^/CD44^low^, while ECs are CD24^neg^/CD44^neg^ (**Fig. S1F**), as we validated by qPCR, showing the expected enrichment for cell type-specific genes in each sorted population (**Fig. S1G**). We confirmed that the median CellRox fluorescent intensity levels were highest in stem cells compared to Paneth cells or ECs (**Fig. 1F-H**).

We next examined ROS distribution *in vivo*. Since we could not measure ROS levels directly in the intact intestine, we adapted a protocol for epithelial fractionation to separate villi and crypts. Freshly isolated crypts readily showed high CellRox levels, whereas the villi displayed very weak fluorescence, confirming that the ROS gradient is conserved *in vivo* (**Fig. S1H-I**).

### Altering ROS levels skews cell fate decisions in organoids

We then investigated the functional significance of the observed heterogeneous distribution of ROS in the intestine. We cultured intestinal organoids in the presence or absence of two redox modulators: menadione to increase ROS levels and N-acetylcysteine (NAC) to quench them (Ngo *et al*, 1991; Aldini *et al*, 2018). Interestingly, we found that both drug treatments had a remarkable impact on organoid morphology and CellRox fluorescence: menadione-treated organoids displayed multiple crypts and homogeneously high ROS staining, while NAC administration rapidly arrested organoid growth, producing non-proliferative “enterocysts” (Serra *et al*, 2019), that presented scarcely detectable ROS levels (**Fig. 2A**). Accordingly, menadione-treated organoids grew larger than controls, while NAC treatment considerably reduced their size (**Fig. 2B**). Importantly, these morphological changes were reflected by skewed cell fates: organoids grown in the presence of menadione showed significantly increased proliferation and reduced ECs differentiation, while NAC-treated organoids were forced toward ECs differentiation and presented no residual proliferative cells (**Fig. 2C-D**). These findings show that ROS levels regulate the balance between self-renewal and differentiation in intestinal organoids.

**Figure 2.**
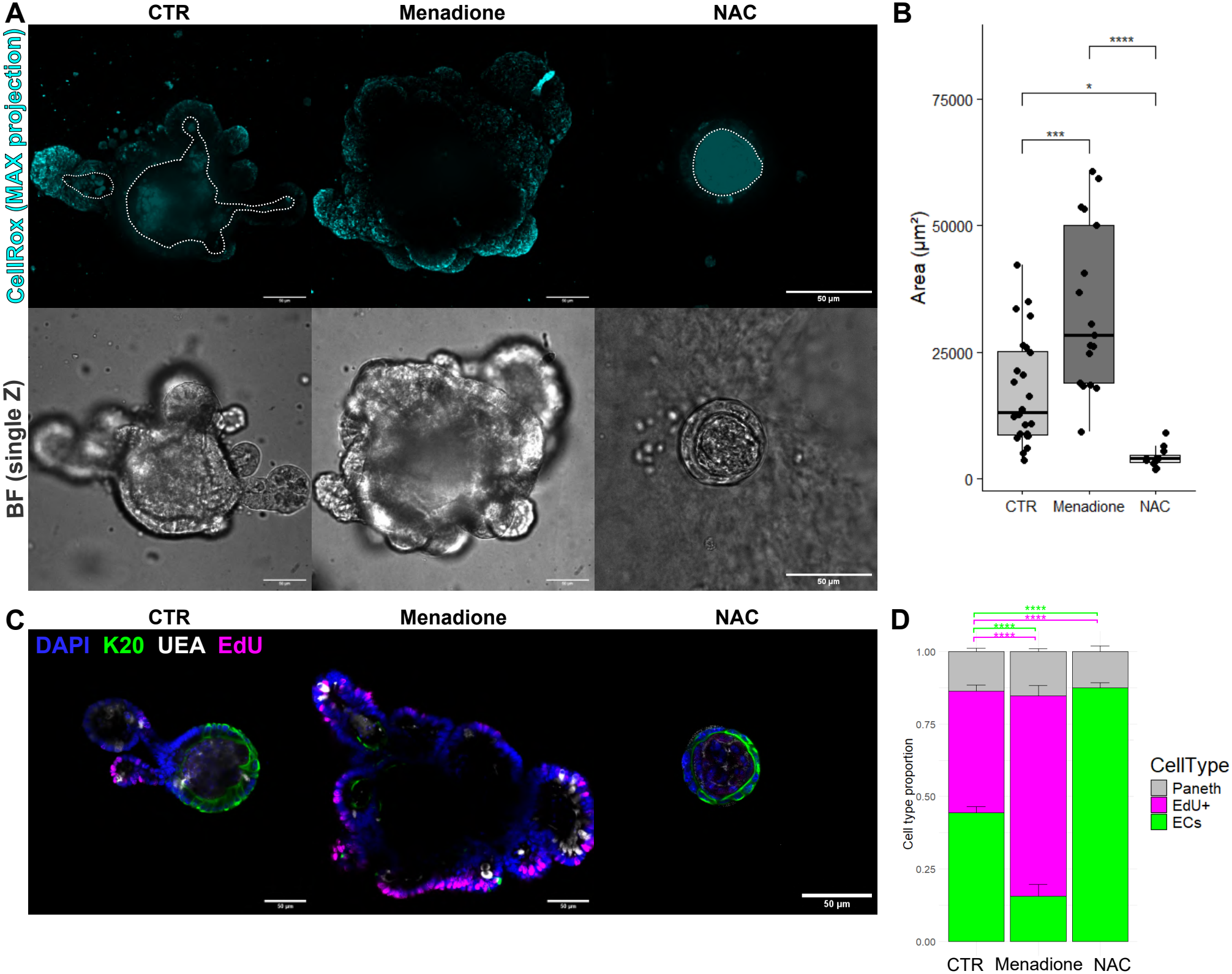
Altering ROS concentration skews cell fate decisions in organoids. **A.** Representative image of CellRox staining (in cyan) and corresponding BF in live organoids after 4d of 10μM menadione or 5mM NAC treatment. Lumen autofluorescence is presented in grey pseudocolor; Z-projections of whole organoids. **B.** Quantification of the organoid cross-sectional area (μm^2^) for the conditions in A. Anova with post-hoc Tukey correction; * p-value<0.05, *** <0.001, **** <0.0001. **C.** Immunofluorescence for cell identity markers of the same timepoint and conditions as in A. **D.** Quantification of the cell populations from the staining in C. Poisson log-linear multinomial model with likelihood ratio test and post hoc estimated marginal means (Benjamini–Hochberg correction); **** p<0.0001, color-coded based on the cell type considered.

Of note, we chose to use EdU staining to track stem/proliferative cells compared to Ki67, to exclude Ki67+/EdU- cells, potentially representing committed progenitors and not actively proliferating stem cells. In fact, most Ki67+/EdU- cells localized in the crypt or neck of organoids and represented a vast majority of the cells that could not be assigned to a specific category based on EdU, UEA or K20 staining (**Fig. S2A-B**). The few remaining cells (less than 10%) denoted other cell types, such as Muc2+ Goblet cells and ChgA+ enteroendocrine cells (**Fig. S2C**); due to the low frequency of these cells in organoids, we did not score them further.

### ROS levels direct the fate of stem cells and Paneth cells, but not enterocytes

We then asked how changes in ROS levels affect the fate of different intestinal cell types. To test this, we altered ROS levels in organoids enriched for different cell types (**Fig. 3A and S3A**). While, as expected, ROS global increase by menadione in stem cell organoids did not have any noticeable effect, NAC treatment arrested stem cell proliferation and induced robust absorptive cell differentiation (from 14% ECs to 94% ECs in the presence of NAC) (**Fig. 3B-C and S3B-C**). These results are consistent with the notion that stem cells need to reduce their ROS levels in order to successfully differentiate.

**Figure 3.**
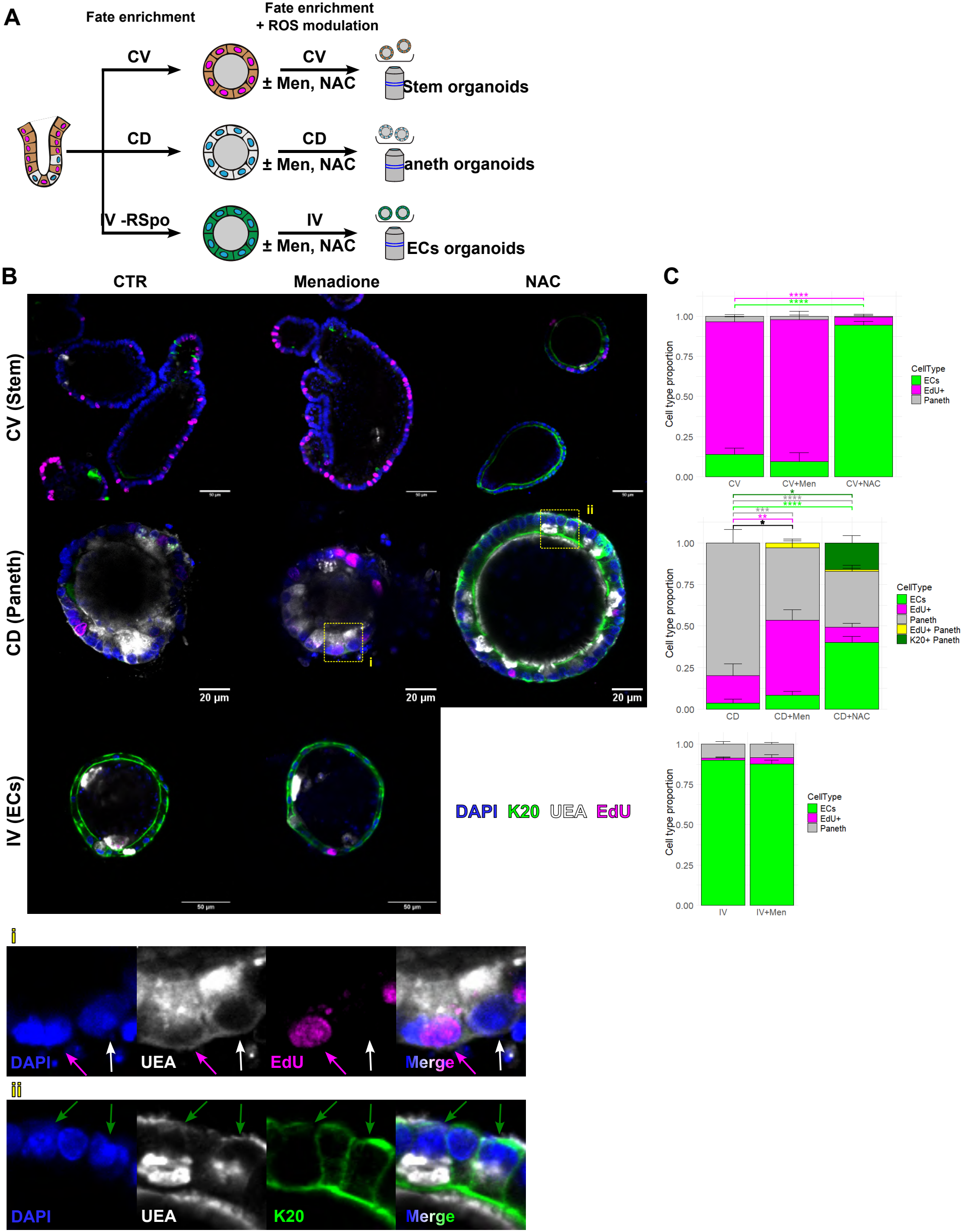
Cell type-specific ROS modulation affects the fate of stem and Paneth cells, but not enterocytes. **A.** Schematic of the protocol for fate enrichment followed by ROS modulation (10μM menadione or 5mM NAC). Fate enrichment duration is 6d for CV and CD, 2d for IV -RSpo; ROS modulation period is 3d for all three protocols. **B.** Immunofluorescence for cell identity markers at the final timepoint for fate enrichment followed by menadione or NAC treatment. i: magnification of the boxed area showing a Paneth cell with nuclear EdU (pink arrow) and a normal Paneth cell (white arrow) in a menadione-treated Paneth organoid. ii: magnification of the boxed area showing cells double positive for UEA and K20 (dark green arrows) in a NAC-treated Paneth organoid. No organoids from the IV+NAC condition survived until the end of the experiment. **C.** Quantification of the stainings in B. Poisson log-linear multinomial model with likelihood ratio test and post hoc estimated marginal means (Benjamini–Hochberg correction). * p-value<0.05, ** <0.01, *** <0.001, **** <0.0001, color-coded based on the cell type considered.

Intriguingly, we found that ROS modulation has striking effects on Paneth cell-enriched organoids grown in Wnt activating and Notch suppressive medium. Menadione significantly increased the proportion of proliferative cells, notwithstanding the Notch inhibition by DAPT. Surprisingly, menadione also triggered the re-entry into the cell cycle of some differentiated Paneth cells, as indicated by the abnormal appearance of proliferating Paneth cells, co-stained by both EdU and UEA staining (**Fig. 3B-C and S3B-C**). On the other hand, ROS quenching by NAC induced the expression of the ECs marker Keratin 20 (K20), resulting in the unusual co-expression of the absorptive and secretory markers K20 and UEA in about 15% of the cells (**Fig. 3B-C, Fig. S3B-C**).

NAC-treated enterocysts did not survive for the full treatment period, suggesting that even the low ROS levels present in ECs may be essential for their viability. By contrast, menadione treatment induced proliferation in enterocysts only occasionally, to a degree that was not statistically higher compared to the standard ECs medium alone (**Fig. 3B-C, Fig. S3B-C**).

Interestingly, similar results were obtained both when ROS modulation happened after fate determination (**Fig. 3A**) and concomitantly with fate establishment (**Fig. S3A**), highlighting the robustness of the approach. Together, these findings indicate that ROS levels regulate cell fate in stem cells and Paneth cells, whereas their effects on ECs fate appear limited, at least in organoids.

### The Nox complex controls ROS levels and stem cell identity

To gather insights into the molecular mechanisms leading to ROS accumulation in stem cells and understand how ROS direct the observed cell fate choices, we next assessed the expression of ROS signaling regulators in different intestinal cell types. For this, we data mined publicly available single cell transcriptomics datasets, both *in vivo* and in organoids (Haber *et al*, 2018; Grün *et al*, 2015). We re-clustered the sequenced cells (**Fig. S4A**) and identified redox-related genes characteristic of intestinal stem cells, Paneth cells or ECs. Paneth cells did not display a specific redox gene signature, possibly due to the limited number of cells sequenced, and were therefore excluded from the analysis. Among the ROS-related genes, we focused our attention on the components of the Nicotinamide adenine dinucleotide phosphate (NADPH) oxidase complex (*Nox1*, *Noxa1*, *Noxo1*, *Cyba, Rac1*), known to produce superoxide species, and found them enriched in stem cells compared to ECs (**Fig. 4A**). To validate our *in silico* findings, we assessed the expression of *Nox1* by single molecule RNA fluorescent *in situ* hybridization (smFISH) and confirmed that *Nox1* is mostly restricted to crypts (**Fig. 4B-C**).

**Figure 4.**
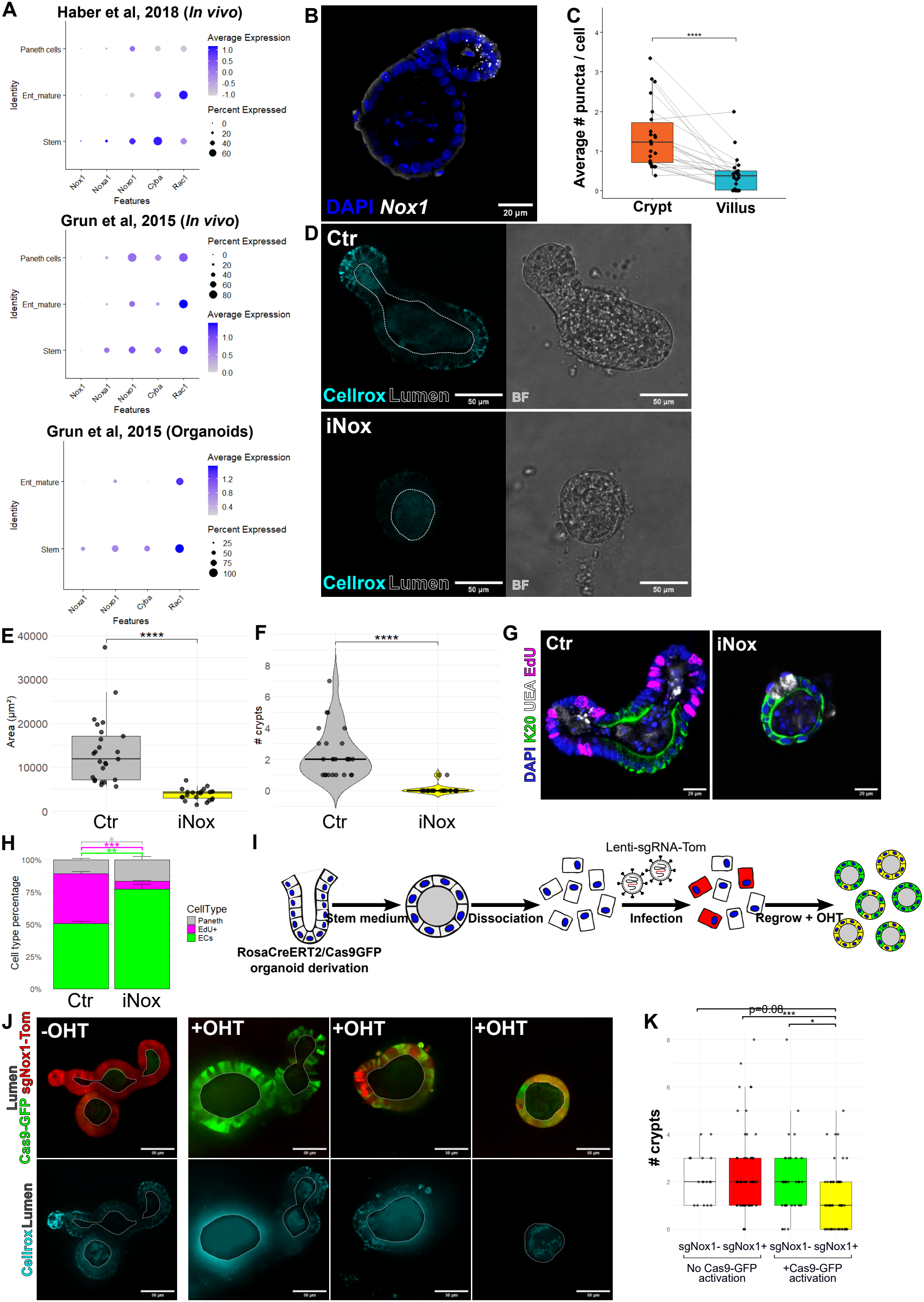
The Nox complex controls ROS levels and identity of stem cells. **A.** Dotplots displaying Nox complex gene expression across stem cells, Paneth cells and ECs (Ent_mature), from the indicated scRNAseq datasets. **B.** smFISH for *Nox1* (white) in adult organoids. **C.** Quantification of the crypt versus villus density of *Nox1* puncta. Paired t-test, **** p-value<0.0001. **D.** Representative live imaging of CellRox staining in adult organoids after 4d treatment with iNox (DPI 0.3μM) compared to control. **E.** Quantification of the organoid cross-sectional area (μm^2^) upon iNox treatment. Unpaired t-test: **** p-value<0.0001. **F.** Quantification of the number of crypts per organoid upon iNox treatment. Unpaired t-test: **** p-value<0.0001. **G.** Immunofluorescence for cell identity markers upon iNox treatment. **H.** Quantification of the staining in H. Poisson log-linear multinomial model with likelihood ratio test and post hoc estimated marginal means (Benjamini–Hochberg correction); * p-value<0.05, ** <0.01, *** <0.001, color-coded based on the cell type considered. **I.** Schematic of the protocol for gene editing in organoids. **J.** Representative live images of infected organoids without (-OHT) or with (+OHT) Cas9-GFP activation: sgNox1-Tom is presented in red, Cas9-GFP in green, CellRox in cyan. Lumen autofluorescence is presented in grey pseudocolor. **K.** Quantification of crypt number in sgNox1-Cas9 organoids, classified according to Cas9 activation and infection efficiency; details about the classification criteria are reported in the *Materials and Methods* section. Anova with post-hoc Dunnett correction; * p-value<0.05, *** <0.001.

To assess the functional role of the Nox complex in stem cell homeostasis, we treated organoids with Diphenyleneiodonium (DPI, herein referred to as iNox), a broad-spectrum inhibitor of NAPDH Oxidases (NOXs) through covalent binding of the flavin coenzyme (O’Donnell *et al*, 1993). Inhibition of Nox activity for 4 days in culture led to a stark reduction in CellRox fluorescence (**Fig. 4D**), which was paralleled by arrested growth, as estimated both by organoid area reduction and failure to bud (**Fig. 4E-F**). Consistent with these morphological and growth changes, iNox-treated organoids displayed an increased proportion of ECs with few residual EdU+ proliferative cells (**Fig. 4G-H**).

We then validated the specificity of Nox1 involvement by genetic deletion in organoids. We designed 3 sgRNAs targeting the *Nox1* gene, that were encoded in Tomato-expressing plasmids to track cells carrying the sgRNAs, and we infected intestinal organoids expressing a CreERT2-dependent Cas9-GFP fusion protein (**Fig. 4I**). In the absence of Cas9 expression, infected organoids developed normally; however, upon 4-Hydroxytamoxifen (4-OHT) administration *in vitro*, organoids exhibited reduced budding and an increased proportion of non-proliferative enterocysts, mimicking the effect of pharmacological Nox inhibition (**Fig. 4J-K**).

These results indicate that the NOX1 complex sustains the high ROS levels in intestinal stem cells, thereby supporting their survival and proliferation in organoids.

### Fetal organoids display uniform ROS levels

Given our findings indicating that ROS levels control cell fate decisions in adult organoids, we next investigated if the role of ROS was also necessary to establish the adult stem cell pool during embryonic intestinal development. We therefore optimized a protocol to derive intestinal organoids from embryonic day E13.5 mouse embryos. As previously reported for organoids derived from E16.5 embryos (Mustata *et al*, 2013; Fordham *et al*, 2013), fetal organoids derived at E13.5 initially developed as round, empty structures, rapidly expanding to large empty cysts (**Fig. 5A**). By immunostaining, we confirmed that cystic organoids expressed the classical fetal markers Yes-associated protein (YAP1) and Stem cell antigen (Sca1), as reported both *in vivo* and in fetal organoids derived from later gestational times (Gregorieff *et al*, 2015; Pikkupeura *et al*, 2023), while they lacked the adult differentiation markers UEA and K20 distinguishing secretory and absorptive cells, respectively; they also exhibited homogeneous cell proliferation, without any sign of compartmentalization (**Fig. 5B**). We then analyzed ROS levels and found that H_2_O_2_ distribution was also homogeneous in fetal organoids, both by CellRox live staining and by HyPer7 ox/red ratio (**Fig. 5C-D**). The HyPer7 ratio in fetal progenitors was lower than that in adult stem cells and similar to that in enterocytes (**Fig. 5E**). This pattern suggests that differences in ROS levels may help discriminate fetal progenitors from adult stem cells.

**Figure 5.**
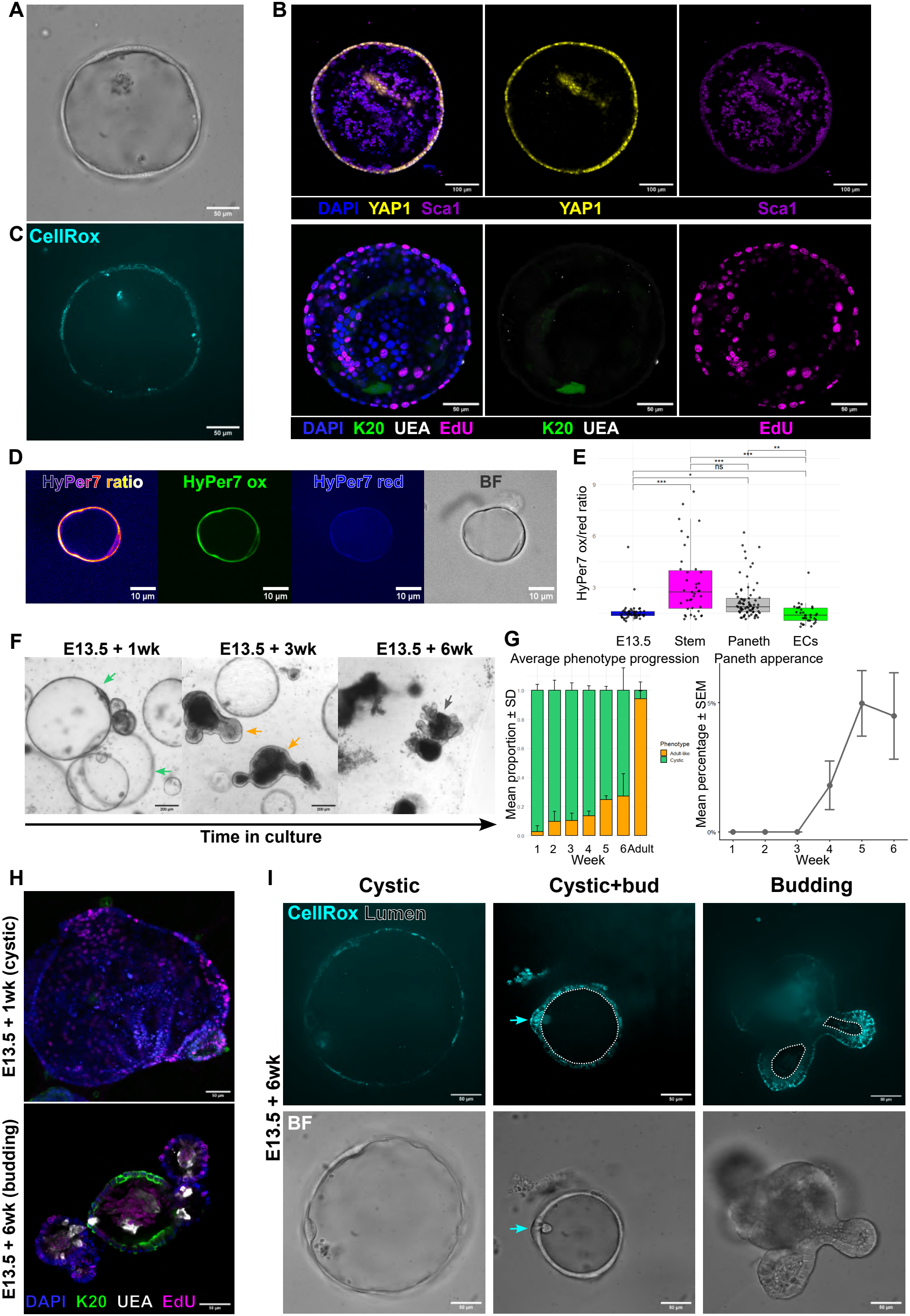
Fetal organoids display homogeneous ROS levels and can mature spontaneously *in vitro.* **A.** Representative BF image of fetal organoids in culture. **B.** Immunofluorescence staining for the indicated cell identity markers in organoids. DAPI=nuclei, YAP1 and Sca1=fetal markers, K20=ECs, UEA=Paneth cells, EdU=proliferative cells. **C.** Representative image of CellRox live staining from the fetal organoid in A. **D.** Representative live imaging of fetal organoids infected with the HyPer7 construct, showing ox/red ratio (fire LUT), the separate channels from the reduced (blue) and oxidized (green) form, and brightfield images. **E.** Comparison of the average HyPer7 ox/red ratio in fetal progenitors versus adult cell types. Anova with post-hoc Tukey correction; * p-value<0.05, ** <0.01, *** <0.001. **F.** Fetal organoid progressive morphological maturation at the indicated timepoints in culture. Arrowheads are color-coded for the phenotype they indicate: green for cystic, orange for adult-like, and grey for Paneth cell-presenting organoids. **G.** Quantification of the fetal organoids phenotypes at the indicated times in culture: proportion of cystic versus adult-like (left), percentage of organoids presenting a crypt with at least one recognizable Paneth cell (right). **H.** Immunofluorescence of adult differentiation markers in fetal organoids upon the indicated time in culture. **I.** CellRox live staining and brightfield images for cystic, early budding (cyan arrow is pointing to the nascent crypt) and adult-looking fetal organoids at the same timepoint in culture of 6 weeks.

With continued passaging, E13.5 organoids changed shape progressively. After 2-3 weeks in culture, the cysts began to deflate and then started to bud. By one month, some organoids closely resembled adult organoids, and granule-rich cells appeared in crypt-like regions, consistent with the emergence of Paneth cells (**Fig. 5F**). The proportion of budding versus cystic organoids increased progressively in time, reaching a 1:3 ratio after 5-6 weeks in culture, around the same time as the emergence of organoids with Paneth cells (**Fig. 5G**). We validated by immunostaining that budding organoids adopted the typical adult compartmentalization between proliferative crypts, containing stem cells and Paneth cells, and villus domains, where differentiated ECs were found (**Fig. 5H**). In line with the transition to a more adult phenotype, budding fetal organoids lost the homogeneous CellRox signal and presented asymmetric fluorescence, only concentrated in the crypts (**Fig. 5I**). Interestingly, even in organoids that still had cystic morphology, CellRox enrichment was evident as soon as an incipient budding event was detectable, even before the emergence of proper crypt domains (**Fig. 5I**, middle panel).

### ROS increase triggers the establishment of the adult stem cell pool

We next asked whether establishing the adult stem cell pool during development depends on redox signaling. To mimic the initial symmetry breaking events that lead to the emergence of adult stem cells and their differentiated lineages (Serra *et al*, 2019), and to test redox dependence at this stage, we treated cystic fetal organoids with menadione for 3 days and then cultured them for 2 more days without the drug (**Fig. 6A**). After 3 days of menadione treatment, most fetal organoids still displayed no differentiated cells and consistently maintained the cystic phenotype just like untreated organoids (**Fig. 6B-C**). Two days after menadione washout, instead, almost 40% of organoids efficiently matured, developing proper crypt and villus domains as adult organoids, while more than 80% of untreated fetal organoids remained cystic within this timeframe (**Fig. 6B-C**). NAC-treated organoids, instead, failed to break symmetry: they quickly stopped proliferating and formed enterocysts after three days of treatment, whether followed or not by washout (**Fig. S5A-B**). Importantly, the CellRox distribution matched the observed morphological changes: budding organoids triggered by menadione presented ROS accumulation in crypts (**Fig. 6B**), while NAC completely quenched ROS levels in enterocysts (**Fig. S5A**). These experiments revealed that menadione removal (2 days washout) was essential for proper organoid maturation and compartmentalization in crypts and villus domains. Indeed, organoids cultured in the continuous presence of menadione for 5 days without washout displayed some morphological rearrangements, but no emergence of differentiated K20+ ECs (**Fig. S5C-D**). Consistent with our results in adult organoids, 5 days of NAC in fetal organoids also reduced proliferation and increased the proportion of enterocysts (**Fig. S5C-D**).

**Figure 6.**
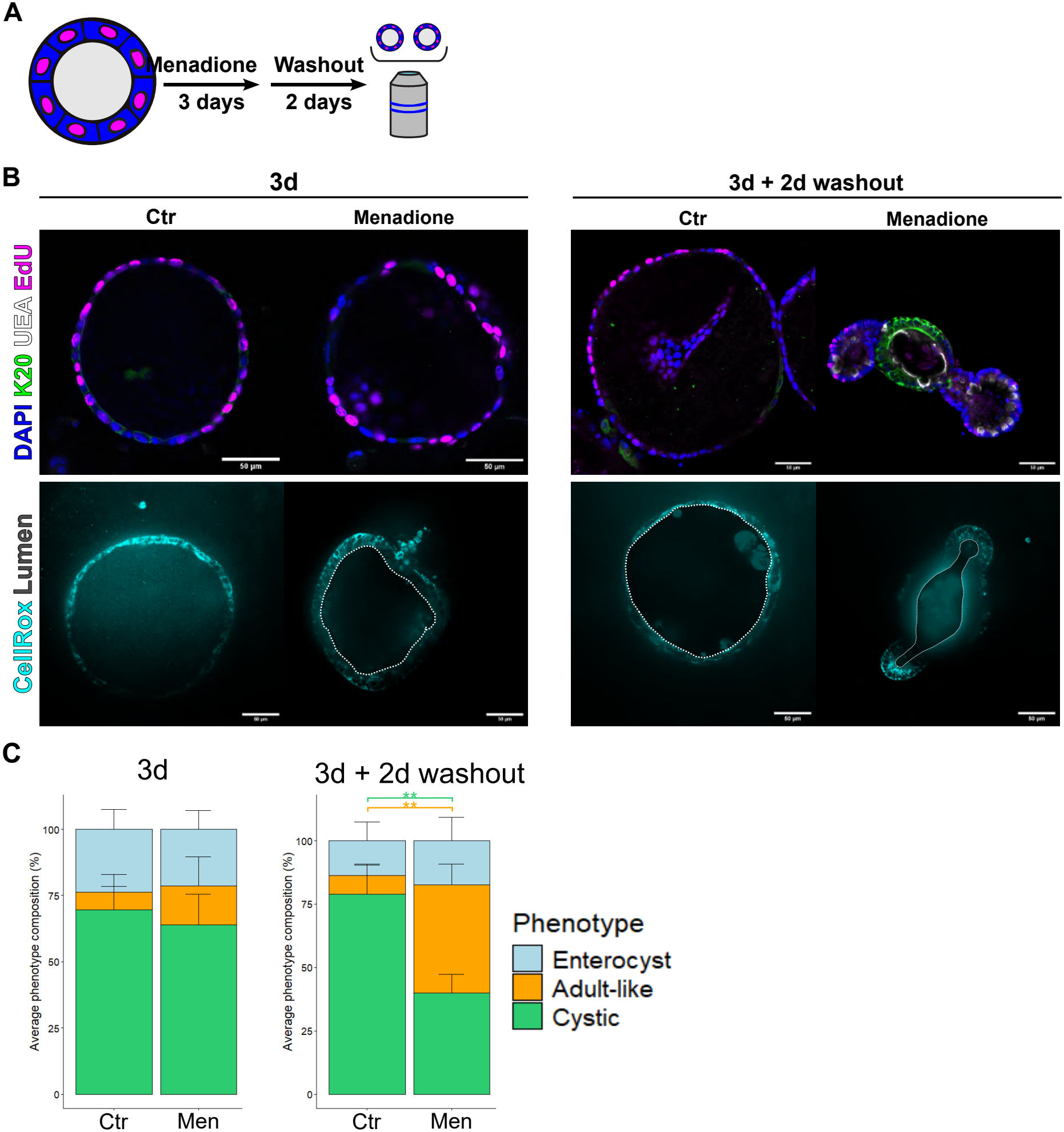
ROS increase triggers the premature establishment of the adult stem cell pool in fetal organoids. **A.** Schematic of the protocol for ROS-induced symmetry breaking. **B.** Immunofluorescence for adult cell identity markers (upper panel) and live imaging for CellRox (lower panel) post 20μM menadione treatment for 3d, followed or not by a 2d washout. Lumen autofluorescence is presented in grey pseudocolor. **C.** Quantification of the proportion of fetal organoids presenting the indicated phenotypes upon 3d of 20μM menadione treatment, followed or not by a 2d washout, versus control. PERMANOVA for global compositional differences, and beta-binomial models with Holm correction for phenotype-specific comparisons; **p-value <0.01, color-coded based on the phenotype considered.

Together, these experiments reveal a conserved role for ROS signaling in coordinating intestinal cell fate both during development and in adult homeostasis. In fetal intestinal organoids, ROS signaling triggers self-organization and symmetry breaking and promotes the establishment of an adult-like intestinal stem cell pool.

## DISCUSSION

We show here that ROS provide a conserved additional layer of regulation for intestinal cell fate decisions during fetal development and adult homeostasis, that could also possibly be employed in regeneration. Using the fluorogenic probe CellRox, we initially found that ROS levels differ across small intestinal compartments, both *in vivo* and in organoids. The more sensitive HyPer7 sensor further resolved differences between differentiated lineages, with Paneth cells exhibiting a higher oxidation ratio than ECs.

The ROS heterogeneous distribution suggested a functional role: treatment with redox modulators in culture allowed us to skew the cell composition of organoids towards proliferation or differentiation. These experiments pointed to a stem cell-specific dependency on ROS, but they did not address the possibility that differentiated lineages might equally detect and respond to changes in ROS levels. To address this question, we challenged both Paneth cell- and EC-enriched organoids with menadione and NAC; ECs displayed a negligible response to ROS increase. This could reveal that ECs are independent of ROS levels, or it may be due to the technical difficulty of maintaining ECs in culture for extended time. Indeed, while we validated the presence of a crypt/villus ROS gradient *in vivo*, it remains to be established whether ROS alterations affect intestinal cell fate decisions *in vivo*.

Paneth cells, however, showed a peculiar phenotype: ROS suppression induced the appearance of K20+ Paneth cells, suggesting a ROS-dependent transdifferentiation from the secretory to the absorptive lineage and corroborating our observation that, indeed, Paneth cells’ and ECs’ differentiation depends on intrinsically different redox statuses. Intriguingly, menadione triggered the appearance of EdU+ Paneth cells, suggesting that increased ROS levels can induce exit from the G_0_ state and cell cycle re-entry. Dedifferentiation and reactivation of stem cell programs in differentiated lineages have been documented in the intestine under regenerative conditions: ECs (Tetteh *et al*, 2016), Paneth cells (Jones *et al*, 2019) and Dll1+ secretory progenitors (Van Es *et al*, 2012) can all contribute to replenishing the stem cell pool upon ablation, although the relative contribution of different lineages is still unclear. In line with our findings, it has recently been reported that ROS help shaping Paneth cells identity, driving a shift toward cellular plasticity and dedifferentiation, while reducing antimicrobial peptide production and promoting metabolic reprogramming through a Cdc42-dependent mechanism (Yang *et al*, 2026).

ROS are known to drive regeneration in multiple animal models (Vullien *et al*, 2025), but the evidence in mammalian species is limited (Bai *et al*, 2023), also due to the poor regenerative capacity of mammals compared to other vertebrates. ROS accumulation at injury sites is supported by local ROS production in many models: this has been directly linked to superoxide production by components of the Nox complex family (Gauron *et al*, 2013). Nox-mediated signaling has also been shown to drive the transition from quiescence to active proliferation in neural stem cells (Donval *et al*, 2024).

Interestingly, re-analysis of publicly available scRNAseq datasets showed that components of the Nox1 complex are more highly expressed in adult intestinal stem cells than in differentiated cells, consistent with our smFISH data for *Nox1*. In the colon, where *Nox1* is strongly expressed, it has been shown to support stem cell function (Coant *et al*, 2010; van der Post *et al*, 2021), and variants in human *NOX1* have been linked to very early-onset IBD (Hayes *et al*, 2015). The small intestine expresses lower overall levels of *Nox1* than the colon, but expression is concentrated in the crypts (Matziouridou *et al*, 2018; van der Post *et al*, 2021). This suggests that Nox1 could sustain the elevated ROS levels we detected in intestinal stem cells.

Indeed, Nox complex inhibition or CRISPR-mediated *Nox1* genetic deletion led to a marked reduction in organoid size, budding and cell proliferation, and to the formation of CellRox-low enterocysts, similar to the phenotype elicited by NAC treatment. These results suggest that Nox1 activity is responsible for the higher ROS levels in stem cells and contributes to the maintenance of stem cell identity in intestinal organoids. However, we cannot exclude that intestinal stem cells may rely on other sources of ROS: a contribution of mitochondria-derived ROS is possible, given the strong reliance of stem cells on their mitochondrial activity (Rodríguez-Colman *et al*, 2017; Schell *et al*, 2017).

In addition to establishing the essential role of ROS in maintaining adult stem cell identity and in regulating the balance between differentiation and self-renewal, we also reveal an important involvement for redox signaling in the establishment of the stem cell pool during development.

Mouse gut morphogenesis leads to the appearance of villi between embryonic day E15.5 and E16.5, and later to invaginated crypts after birth (Chin *et al*, 2017). To mimic this developmental progression *in vitro* and interrogate the possible involvement of ROS in the process, we set up a protocol to culture E13.5-derived small intestinal cells and grow them as fetal cysts, using similar conditions to the ones established for organoids derived from later mouse embryonic stages (Mustata *et al*, 2013). The stability and differentiation of fetal-derived organoids in culture is still controversial: some groups reported a constant phenotype and absence of maturation (Fordham *et al*, 2013; Hansen *et al*, 2023), while others observed spontaneous maturation *in vitro* (Mustata *et al*, 2013; Guiu *et al*, 2019; Navis *et al*, 2019). In our hands, E13.5 fetal organoids displayed a slow but measurable maturation to adult-like budding structures, presenting crypt/villus regionalization and containing adult cell types.

In fetal cysts, ROS distribution is homogeneous, as is cell identity: therefore, we hypothesized that a burst of ROS could underlie the fetal-to-adult transition and mediate the establishment of the adult stem cell pool. Indeed, a transient ROS increase in fetal cysts triggered symmetry breaking; this matches our results in adult organoids, where menadione induced stem cell expansion and prevented EC differentiation. Therefore, we show that ROS levels are implicated in the fetal-to-adult transition in organoids.

Overall, our findings identify ROS signaling as an additional layer of control over cell fate decisions in the small intestine, both during development and in adult homeostasis.

## METHODS

### Reagents and tools

| **Compound** | **Vendor** | **Code** |
|---|---|---|
| CellRox™ Deep Red Reagent | Invitrogen | C10422 |
| Menadione | Sigma | M5625 |
| N-acetylcysteine (NAC) | Sigma | A7250 |
| Diphenyleneiodonium chloride (DPI) | MedChemExpress | HY-100965 |
| Y-27632 | Sigma | Y0503 |
| Chir99021 | Tocris Bioscience | 4423 |
| Valproic Acid | Sigma | P4543 |
| IWP-2 | Sigma | I0536 |
| DAPT | Sigma | D5942 |
| 4-Hydroxytamoxifen (4-OHT) | Sigma | H6278 |
| EdU | Biosynth | NE08701 |
| Click-iT™ EdU Cell Proliferation Kit | Invitrogen | C10640 |
| AccuMax | Sigma | A7089 |
| Cell Recovery Solution | Corning | 354253 |
| EDTA | Millipore | E6765 |
| DNAse I | Millipore | D4527 |
| Matrigel | Corning | 354234 |
| DMEM/F12 | Thermo Fisher Scientific | 11039- 047 |
| Penicillin/Streptomycin | Thermo Fisher Scientific | 15140122 |
| EGF | PeproTech | 315-09 |
| Noggin | Institut Curie Recombinant protein Facility | - |
| R-Spondin 1 | Institut Curie Recombinant protein Facility | - |
| B27 | Thermo Fisher Scientific | 12587- 010 |
| Blasticidin S hydrochloride | Sigma | 15205 |
| Amicon Ultra Centrifugal Filters | Millipore | UFC910024 |
| FBS | Thermo Fisher Scientific | 10500064 |
| BSA | Sigma | A3311 |
| Triton-X100 | Invitrogen | #10717503 |
| Paraformaldehyde | Euromedex | 15710 |
| TSA Cyanine 3 Reagent Pack | Quanterix | SAT704A001EA |
| Aqua-Poly/Mount | Polysciences | 18606-20 |
| RNAscope Multiplex Fluorescent Reagent Kit v2 | ACD | 323100 |
| 8-well chamber slides | Ibidi | 80827 |
| Glycerol | Sigma | W252506 |
| RNeasy Mini Kit | Qiagen | 74104 |
| SuperScript™ IV Reverse Transcriptase | Invitrogen | 18090050 |
| PowerSYBR Green PCR Master Mix | Applied Biosystems | 4367659 |
| MicroAmp Optical 96-Well Reaction Plate | Applied Biosystems | N8010560 |
| MicroAmp Optical Adhesive Film | Applied Biosystems | 4311971 |
| pLentiCMV_HyPer7RgDAAO | addgene | #217653 |
| Lenti-sgRNA-Tomato (LRT)<br>[GFP swapped for Tomato in-house] | addgene | #65656 |
| pMD2.G | addgene | #12259 |
| psPAX2 | addgene | #12260 |
| Polyethylenimine (PEI) | Tebu bio | P017-2 |
| TransDux | System Biosciences | LV850A- 1 |

### Mice

All studies and procedures involving animals were in accordance with the recommendations of the European Community (2010/63/UE) for the Protection of Vertebrate Animals used for Experimental and other Scientific Purposes. All mice were housed and bred in a specific-pathogen-free barrier facility with a 12:12 h light–dark cycle and food and water available *ad libitum*. Mice were culled by cervical dislocation if adults or decapitated in the case of embryos. All mice lines used were bred in a mixed genetic background: R26CreERT2 (MGI: 3790674) crossed to R26-LSL-Cas9-GFP (MGI: 25263330), R26mTmG (MGI: 3722404), or WT. Genotyping was performed by PCR on genomic DNA from ear samples. Mouse colony organization was handled using the software MiceManager: https://infenx.com/micemanager-lab-rodent-colony-management-software/.

### Organoid derivation, culture, fate enrichment

Adult organoids were derived from the small intestine of 2- to 5-month-old mice using the same protocol previously adopted by our group (Jacquemin *et al*, 2022). Importantly, organoids were resuspended and plated in a mixture of 40% organoid medium plus 60% Matrigel.

To obtain villus and crypt *ex vivo* fractions, fractions 1 and 4 from the organoid derivation protocol were checked at the microscope to confirm enrichment of villi and crypts respectively before progressing to live imaging.

Fetal intestinal organoids were isolated from mouse embryos at the E13.5 stage of development, using an optimized protocol based on Imajo *et al*, 2023; the day of plug detection at midday was designated as 0.5 days post-coitus (E0.5). Two to four animals were pulled to generate an organoid line. Fetal small intestines were dissected, opened longitudinally, cut into small fragments and digested in 2mM EDTA in PBS on ice for 30 minutes, then mechanically dissociated by repeated pipetting with a P10 pipette tip mounted on a P1000 tip. After thoroughly washing the EDTA in ice cold PBS, cells were passed through a 40μm filter, resuspended in 40% organoid medium plus 60% cold Matrigel, and plated as 50μl drops in 24-well plates.

Fetal and adult organoids were grown in DMEM/F12 supplemented with 2% Penicillin-Streptomycin, EGF (50ng/ml), R-spondin1 (500ng/ml), Noggin (100ng/ml) and B27 supplement (1:50), which we refer to as ENR medium. Organoids were maintained at 37°C with 5% CO_2_ and medium was changed every other day.

Adult organoids were passaged every 3 to 5 days, while fetal organoids every 4 to 6 days. For both, organoids were harvested in cold Cell Recovery Solution to dissolve the Matrigel, pelleted and mechanically broken into smaller pieces before reembedding in Matrigel and replating.

Fate-enriched organoids were obtained using the following specific media:

- Stem medium: ENR medium + 1mM VPA + 3μM Chir99021, for 6d
- Paneth medium: ENR medium + 10μM DAPT + 3μM Chir99021, for 6d
- ECs medium: EN medium + 1mM VPA + 2μM IWP-2, for 2d

### Virus production and infection

sgRNA sequences were designed in-house using the CHOPCHOP v3 tool (Labun *et al*, 2019) and custom synthesized from Eurofins (**Table 3**). They were then cloned into a Lenti-sgRNA-Tomato plasmid suitable for lentiviral vector packing.

Lentiviral particles were produced by transient transfection using the polyethylenimine (PEI) protocol, starting from 1×10^7^ HEK 293T cells plated in a T75. Cells were transfected with a DNA mix containing the transfer plasmid of interest, psPAX2 packaging plasmid, and pMD2.G envelope plasmid in a 4:3:2 molar ratio. Supernatants were collected at 48h and 72h post-transfection and concentrated using Amicon® Ultra-15 Centrifugal Filter Units to a volume of 300μl. Virus aliquots were stored at -80°C until use.

Before infection, adult organoids were fate enriched for stem cells using the abovementioned protocol to maximize regrowth efficiency. For both fetal and adult organoids, an empirically estimated number of wells in exponential phase of growth was harvested in Cell Recovery Solution. A single cell suspension was obtained by digesting in AccuMax supplemented with 10% DNAse I and 10μM Y27632 for 10 minutes at 37°C, followed by mechanical dissociation pipetting 50 times with a P10 pipette tip mounted on a P1000 tip; dissociation status was monitored by brightfield at a benchtop microscope. Single cells were incubated with 100μl of virus supplemented with 1:100 TransDux, 20μM Y27632 and 10μM Chir99021 for 1.5h at 37°C on a Thermomixer set to 700rpm agitation, manually disrupting the pellet every 15 to 20 minutes with a P10 pipette tip mounted on a P200 tip. The cells-virus mixture was then mixed with 250μl of cold Matrigel and plated as 7 drops of 50μl in 24-well plates. Organoids were regrown in ENR + 10μM Y27632 + 5μM Chir99021 (ENR + 10μM Y27632 only for fetal organoids) for the first 2 days, then switched to ENR + 5μM Chir99021 for 2 more days (ENR only for fetal organoids).

Efficient infection was detected by checking for reporters’ fluorescence, which was detected from 2d post infection for sgRNAs (red from Tomato) and 3d post infection for HyPer7 (green from oxidized HyPer7). Following the appearance of fluorescence, HyPer7-infected organoids were selected in 2μg/ml Blasticidin to enrich for infected cells. Both HyPer7- and sgRNA-infected organoids were allowed to regain normal morphology upon Chir99021 removal before imaging; they were then replated and, for sgRNA-infected ones, 250nM 4-OHT to induce Cas9-GFP expression was added to the ENR culture medium for 2d, followed by 2d in ENR medium only.

### Live imaging

Live imaging of CellRox was performed using a protocol based on Stedman *et al*, 2021. 5µM CellRox™ Deep Red Reagent was added in the organoids’ medium and incubated for 60 minutes at 37°C. Following incubation, organoids were imaged.

HyPer7-expressing organoids were live imaged using two excitation lasers (405nm for reduced HyPer7 and 488nm for oxidized HyPer7, keeping the same time of exposure and laser power), with emission collected at 500-550nm.

All live imaging for redox sensors was performed on organoids plated in 8-well Ibidi slides with an Inverted Wide Confocal Spinning Disk microscope from Nikon mounting a 40x/1.15 water objective, using MetaMorph software.

Live imaging on fetal organoids to assess the cystic to adult-like transition was performed on a Celldiscoverer 7 microscope from Zeiss, mounting a 5x/0.35 objective. Images were acquired using Zen Blue software, followed by Stitching and Extended Depth of Focus processing.

### Immunofluorescence

Wholemount stainings were done on organoids plated in 8-well Ibidi slides. For EdU staining, a 3h incubation of 10µM EdU diluted in medium preceded fixation. Organoids were fixed in 4% cold paraformaldehyde for 10 minutes at RT, then permeabilized in PBS + 1% Triton X-100 for 45 minutes at RT. EdU signal was then revealed using the Click-iT™ EdU Cell Proliferation Kit according to the manufacturer’s instructions. Samples were incubated with blocking buffer (2% BSA, 5% FBS, 0.3% Triton X-100 in PBS) for 1h at RT. Following blocking, organoids were incubated with 150µl of primary antibodies (listed in **Table 1**) diluted in PBS overnight at RT. The following day, 150µl of appropriate secondary antibodies (listed in **Table 1**) were added together with DAPI (1:1000) in PBS and incubated at RT for 5h. UEA staining (1:200 in PBS) was performed as a last step for 45 minutes at RT. Organoids were stored on PBS+50% Glycerol and images were obtained on a confocal LSM780 or LSM880 microscope from Zeiss using a 40x/1.4 oil or a 25x/0.8 oil objective. Images were captured with ZEN software.

**Table 1:** Antibodies and probes.

| **Target** | **Species** | **Vendor** | **Code** | **Use** |
|---|---|---|---|---|
| CD24-PE | Rat IgG2b, κ | BD | 553262 | 1:300 |
| CD44-PE Cy7 | Rat IgG2b, κ | BioLegend | 103029 | 1:300 |
| ChgA | Rabbit | Immunostar | 20086 | 1:200 |
| Fabp2 | Goat | R&D Systems | AF1486 | 1:200 |
| Cytokeratin 20 (K20) | Rabbit | Cell Signaling Technology | 130163 | 1:200 |
| Ki67 | Rabbit | Abcam | Ab15580 | 1:200 |
| Mucin2 | Rabbit | Proteintech | 27675-1-AP | 1:200 |
| Sca1 | Rat | BD | 553334 | 1:50 |
| Ulex Europaeus Agglutinin I (UEA I), Rhodamine | - | Vector Laboratories | RL-1062-2 | 1:200 |
| YAP1 | Rabbit | Cell Signaling Technology | 14074 | 1:200 |
| DAPI | - | ThermoFisher | D3571 | 1:1000 |
| Alexa Fluor 488-conjugated anti-rabbit | Donkey | Invitrogen | A21206 | 1:300 |
| Alexa Fluor 488-conjugated anti-goat | Donkey | Invitrogen | A11055 | 1:300 |
| Cy3-conjugated anti-Rat | Goat | Invitrogen | A10522 | 1:300 |
| Alexa Fluor 594-conjugated anti-Mouse | Donkey | Invitrogen | A21203 | 1:300 |
| Alexa Fluor 594-conjugated anti-Rabbit | Donkey | Invitrogen | A21207 | 1:300 |
| Cy5-conjugated anti-Rabbit | Goat | Invitrogen | A10523 | 1:300 |
| Mm-Nox1-C1 probe | - | RNAscope™ | 464651 | 1:1 |

### Single molecule RNA Fluorescent In Situ Hybridization (smRNA-FISH)

smRNA-FISH was performed using the RNAscope Multiplex Fluorescent Reagent Kit v2, according to the manufacturer’s recommendations. Briefly, organoids were incubated with H_2_O_2_ for 10 minutes and then permeabilized for 1h in Triton X-100 1%. Samples were incubated with Protease III at 40°C for 15 min, before hybridization with the target oligonucleotide probes; the complete list of RNAscope probes used is provided in **Table 1**. Probe hybridization, amplification and binding of dye-labeled probes were performed sequentially, all at 40°C. DAPI diluted in PBS was added for 1h at RT to counterstain nuclei. Imaging was performed on a confocal LSM780 microscope from Zeiss, using a 40x/1.4 oil objective.

### Image quantification pipeline

- **Organoid area quantification** was performed by manually defining and measuring in Fiji the cross-sectional area of the organoid, based on brightfield images.
- **Cell type quantification** was performed by manually scoring all cells in a representative Z plane per organoid for the selected cell identity markers (EdU/Ki67 for stem/proliferative cells, UEA for Paneth cells, K20/Fabp2 for ECs). Cells expressing multiple markers at the same time (EdU+ UEA+, K20+ UEA+) were also annotated and scored accordingly. Cells expressing none of the markers were recorded, but subsequently excluded from quantification, plotting and statistics computing.
- **Fetal organoids phenotypes** were manually classified as cystic or adult-like based on the presence of at least one budding event; enterocysts were defined as round organoids measuring <100µm in diameter and presenting <3 EdU+ cells per Z stack.
- **Gene edited organoids** were scored according to the proportion of infected cells: organoids were counted as non-red for <50% of infected cells in the organoid and red for >50% of infected cells in the organoid. Cas9-GFP induction with R26CreERT2 was highly efficient, so upon 4-OHT addition all organoids were counted as expressing active Cas9. Therefore, we identified four categories: “no Cas9-GFP activation, sgNox1-”, “no Cas9-GFP activation, sgNox1+”, “+Cas9-GFP activation, sgNox1-” and “+Cas9-GFP activation, sgNox1+”, the latest representing organoids potentially KO for the gene of interest.
- **CellRox quantification** was performed by manually selecting the crypt and villus regions (excluding the lumen) from the same Z plane and calculating the ‘Mean grey value’ in the Cy5 channel, followed by background subtraction. In the case of the *ex vivo* quantification, crypts and villi were independently quantified for the ‘Mean grey value’, and all values were expressed as a fold over the average CellRox intensity in crypts.
- **HyPer7 quantification** for the determination of ROS levels was performed by calculating the ratio of fluorescence from the two readings (ex488/ex405, em500-550) on a per-cell basis with the RatioPlus plugin in Fiji. Crypt cells were classified as stem cells based on wedge shape morphology or Paneth cells based on cytoplasmic granularity in the brightfield channel; villus-localized cells without any cytoplasmic granularity were assigned as ECs. Cells that could not be assigned based on the above criteria were not counted in the subsequent analyses.
- **smRNA-FISH quantification** was performed in Fiji. A maximum-intensity projection was generated from three consecutive Z-slices for each image. Two regions of interest (ROIs), corresponding to the crypt and villus compartments, were delineated using the freehand selection tool. Nuclei were segmented independently in each ROI using the StarDist 2D plugin with the Versatile (fluorescent nuclei) model, followed by manual correction where necessary. Punctate fluorescence of smRNA-FISH signal was quantified by setting a common intensity threshold on the full-channel projection and applying to both ROIs. Thresholded images were converted into binary masks, and fluorescent puncta were counted using the ‘Analyze Particles’ function (area range: 0.08–1.0 µm²; circularity range: 0.30– 1.00). The number of puncta was normalized to the corrected number of nuclei in the corresponding compartment to obtain the average puncta-per-cell ratio.

### RNA extraction, retrotranscription, qPCR

Total RNA was isolated using RNeasy Minikit, followed by purification from DNA contamination with RNAse-free DNAse treatment from the same kit. RNAs were reverse-transcribed with the SuperScript™ IV Reverse Transcriptase kit. Quantitative PCR was performed using the PowerSYBR Green PCR Master Mix kit on a QuantStudio5 real-time PCR system (Applied Biosystems) and analyzed with Design & Analysis software, version 2.8.0. The values obtained were normalized to Gapdh levels using the 2^-ΔCt^ method. Primers used for qPCR analysis were designed in-house and custom synthesized from Eurofins (**Table 2**).

**Table 2:**
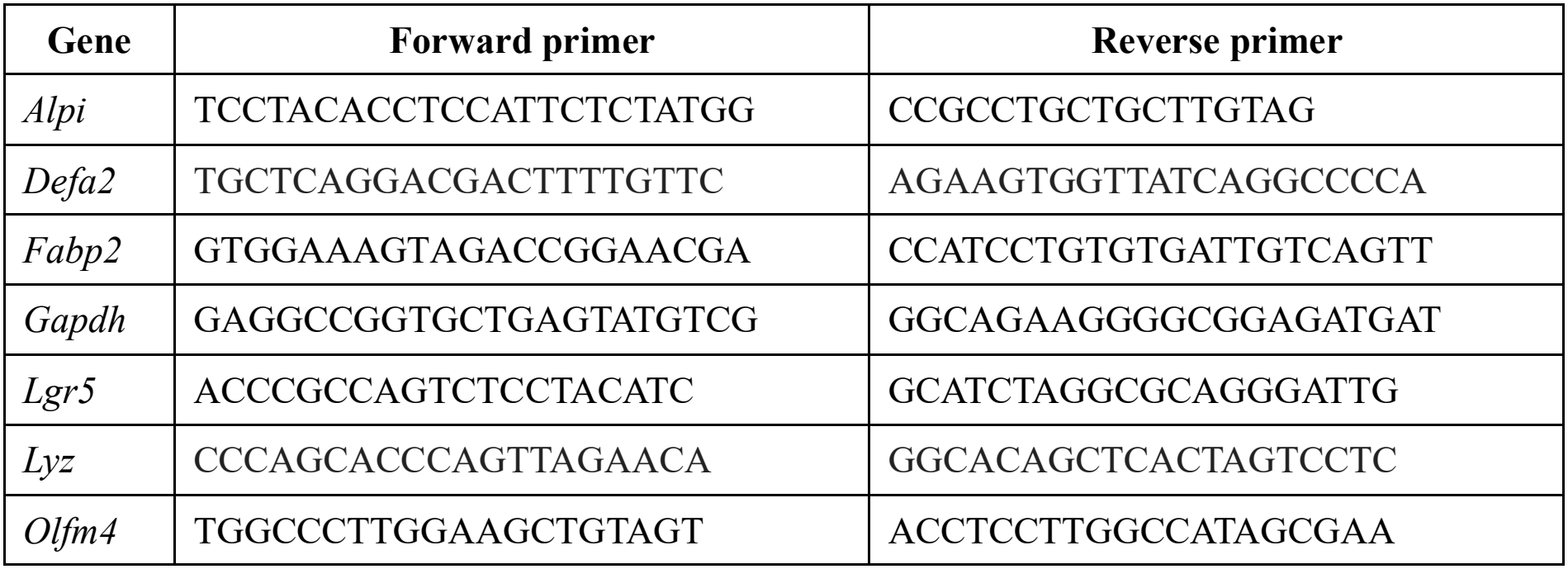
Primers.

**Table 3:**
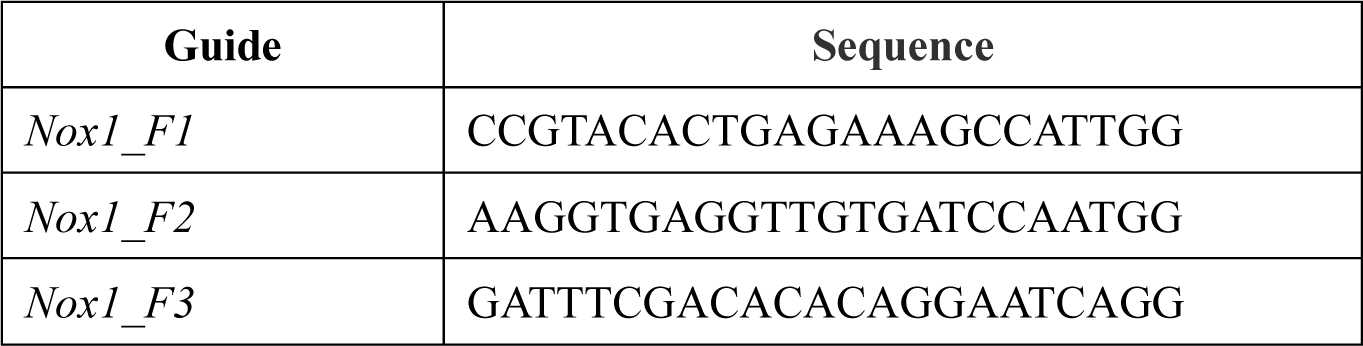
sgRNA.

### Fluorescent Activated Cell Sorting (FACS)

Organoids in exponential phase of growth were harvested in Cell Recovery Solution and digested to single cells in AccuMax supplemented with 10% DNAse I and 10μM Y27632 for 12 minutes at 37°C, followed by mechanical dissociation pipetting 50 times with a P10 pipette tip mounted on a P1000 tip. The single cells suspension was washed in flow buffer and stained for 30 minutes on ice with the appropriate antibodies (**Table 1**); DAPI 1:1000 for live/dead discrimination was added to the tubes right before reading at FACSAria Fusion (BD Biosciences) cell sorter. All data were analyzed using the FlowJo software (V10.0.7).

### scRNA-Seq analysis

For the organoid dataset from Grün *et al*, 2015, raw counts were downloaded from NCBI GEO, GSE62270 (GSE62270_data_counts_Whole_Organoid_Replicate_1.txt) and analyzed in Seurat (v4.4.0) in R (v4.4.2), using the parameters indicated in the original analysis, with the following changes. Features (genes) detected in at least 2 cells and cells having >3000 transcript counts (nCount_RNA) were retained for further analysis. Log Normalization was performed. PCA dimensions 1:15 were used for the FindNeighbours and UMAP steps, and clustering was performed using a resolution of 0.4. A cluster of enteroendocrine (EEC) cells was manually defined based on the expression of marker *Chgb* (count >4). For in vivo lineage tracing data from Grün *et al*, 2015, raw counts were downloaded from GSE62270 (GSE62270_data_counts_YFPpos.txt). Analysis was performed using similar parameters as in the organoid dataset, except clustering was performed using a resolution of 0.2. Cluster labels were assigned based on the expression of markers *Lyz1* (Paneth), *Chgb* (EECs), *Alpi* (ECs), *Muc2* (Goblet), *Lgr5* and *Mki67* (Stem/TA cells). Cell specific markers were found using the FindMarkers tool. For the Haber *et al*, 2018 dataset (GSE92332), analysis was run according to the code available from the authors’ repository (github.com/adamh-broad/single_cell_intestine), followed by manual merging of redundant clusters to isolate the main cell types of interest.

### Statistics and reproducibility

All experiments presented in the paper were performed at least three times, unless differently stated. Statistical analyses and graph plotting were conducted using custom-made codes in RStudio. The types of statistical tests and significance levels are described in the respective figure legends.

## Data availability

This study did not generate new unique reagents. All raw data supporting the conclusions, custom-made code, and additional information are available upon request from the corresponding author, Silvia Fre.

## Acknowledgements

The authors thank Dr. Shahragim Tajbakhsh for sharing the R26mTmG reporter line. The authors acknowledge the Cell and Tissue Imaging Platform PICT-IBiSA, member of the national infrastructure France-Bioimaging (https://ror.org/01y7vt929), supported by the French National Research Agency (ANR-24-INBS-0005 FBI BIOGEN), for assistance with imaging. We also acknowledge the Institut Curie Recombinant Protein Facility for providing R-spondin and Noggin, the Flow Cytometry and Cell Sorting Platform at Institut Curie for their expertise, and the In Vivo Experimental Facility, particularly Cedrick Pauchard, Mickael Garcia, and Océane Perrocheau, for help in the maintenance and care of our mouse colony. We wish to acknowledge all Fre team members, our colleagues from the Hernandez lab and the Del Bene lab, and Dr. Giada Mura, for technical advice and constructive discussions.

## Author contribution

S.T. and S.F. conceived and designed the experiments. S.T., A.S., M.H., and J.T. performed all experiments. C.R. performed the bioinformatic analysis. S.T. and A.S. performed image analysis and quantification. S.T. curated and interpreted the results and prepared all figures. S.T. and S.F. wrote the manuscript. S.F. provided funding, project administration, and supervision. All authors reviewed and approved the manuscript.

## Supplementary Figure Legends

**Figure S1.**
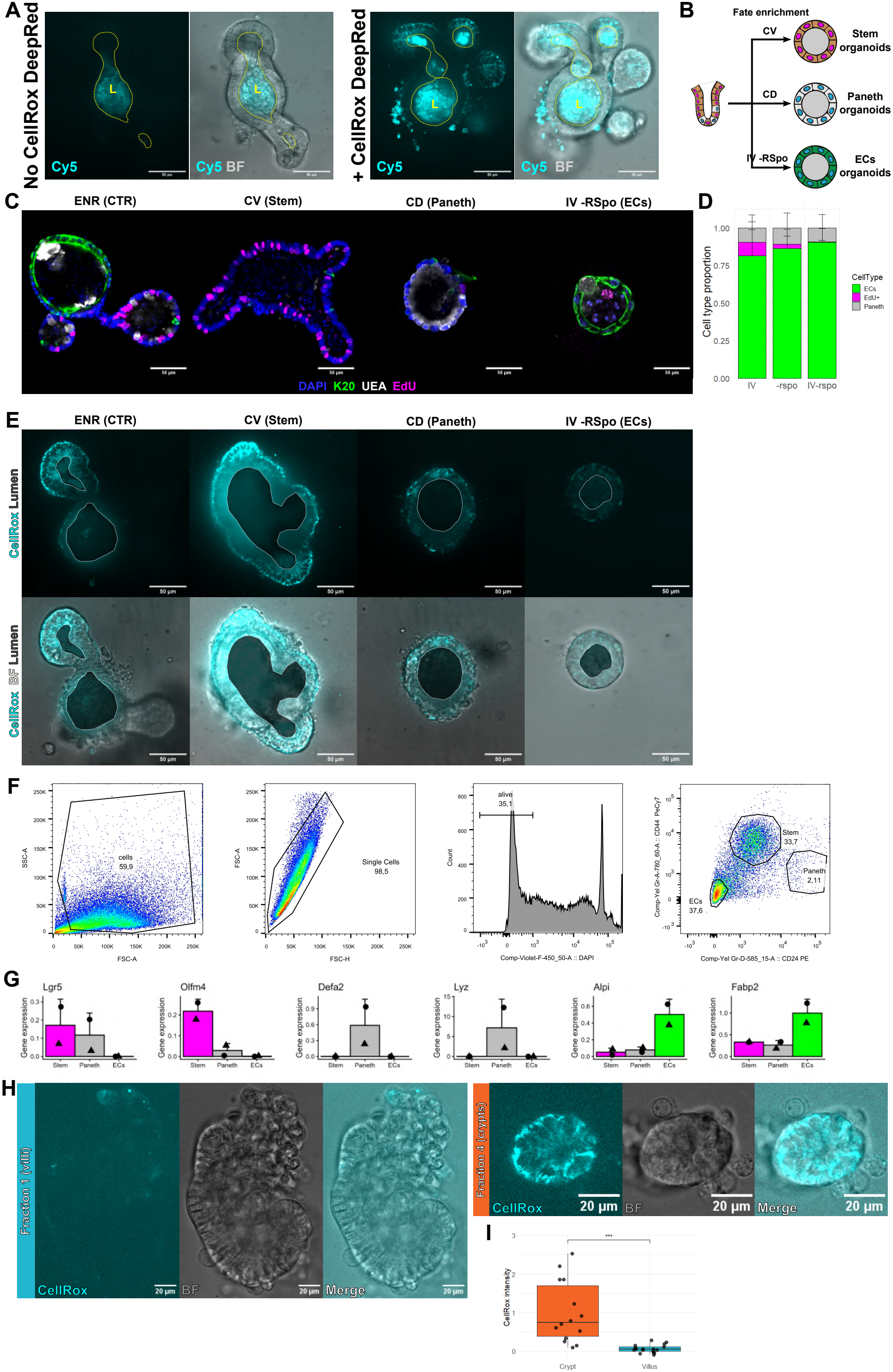
ROS cell type specificity is conserved *in vivo* and in fate-enriched organoids. **A.** CellRox staining showing non-specific autofluorescence in the lumen in the absence of the dye. L=lumen, BF=brightfield. **B.** Summary scheme of the fate enrichment conditions. Time of enrichment is 6d for CV and CD, 2d for IV -RSpo. **C.** Staining of cell identity markers in control ENR condition (CTR) or upon enrichment for the three main organoid subpopulations: stem, Paneth and ECs. **D.** Efficiency of the previously unpublished IV -RSpo protocol to obtain ECs, compared to standard IV protocol and RSpo removal (-RSpo). **E.** CellRox live staining in fate-enriched organoids. Lumen autofluorescence is presented in grey pseudocolor. **F.** Gating strategy for FACS-sorting of organoid-derived cells: gating selection for cells (SSC-A vs FSC-A), singlets (FSC-A vs FSC-H), and alive (DAPI-), followed by cell type separation based on CD24 (Paneth marker) and CD44 (stem cell marker) or double negativity (ECs). **G.** Validation of the gating strategy by qPCR analysis of cell type-specific genes in two replicates. **H.** Representative images of CellRox live staining and brightfield in freshly isolated villi and crypts fractions from small intestine. **I.** Quantification of CellRox intensity in crypt versus villus fraction *ex vivo*. Unpaired t-test, *** p-value<0.001.

**Figure S2.**
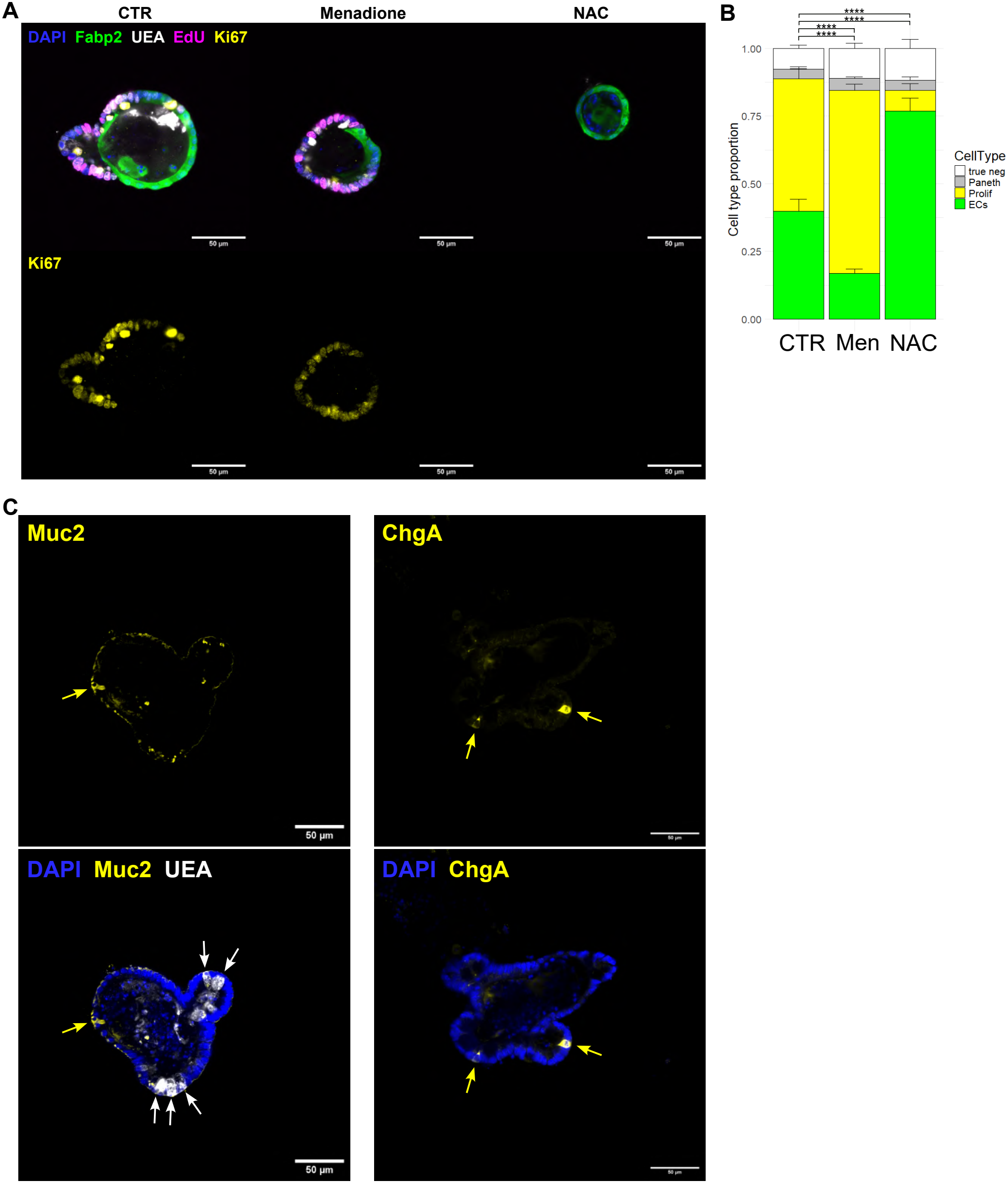
Adult organoids are mainly composed of ECs, Paneth cells and stem cells, with minor contributions from other lineages. **A.** Immunofluorescence for cell identity markers of the same timepoints and conditions as in Fig. 2C and for Ki67, to characterize the unstained (Fabp2-, EdU-, UEA) cell fraction: Ki67 stains all proliferative cells, including EdU+ (stem) and EdU- (progenitor) cells. **B.** Quantification of the cell populations as stained in A. Prolif=Ki67+ cells. Poisson log-linear multinomial model with likelihood ratio test and post hoc estimated marginal means (Benjamini–Hochberg correction), **** p-value<0.0001, calculated independently for ECs (green) and proliferative cells (yellow). **C.** Characterization of rare cell populations in organoids, indicated by yellow arrows: Goblet cells (Muc2+, UEA-; left) and enteroendocrine cells (ChgA+; right). White arrows point to Paneth cells (Muc2-, UEA+).

**Figure S3.**
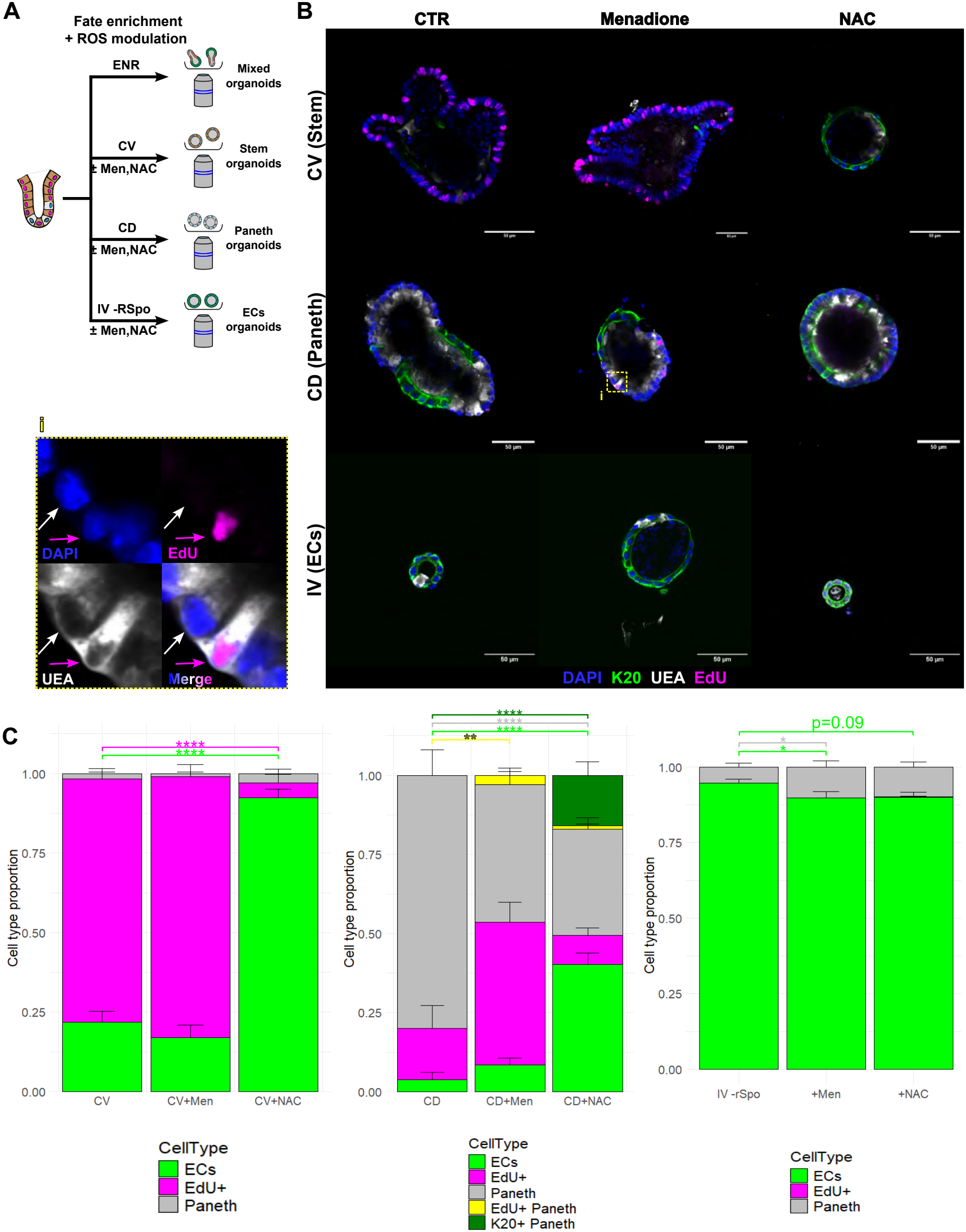
Cell type-specific ROS modulation impairs fate acquisition in organoids. **A.** Schematic of the protocol for fate enrichment and concomitant ROS modulation. **B.** Immunofluorescence for cell identity markers at the final timepoint for fate enrichment upon 10μM menadione or 5mM NAC treatment. i: magnification of the boxed area showing a Paneth cell with nuclear EdU (pink arrow) and a normal Paneth cell (white arrow) in a menadione-treated Paneth organoid. **C.** Quantification of the stainings in B. Poisson log-linear multinomial model with likelihood ratio test and post hoc estimated marginal means (Benjamini–Hochberg correction). * p-value<0.05, ** <0.01, **** <0.0001, color-coded based on the cell type considered.

**Figure S4.**
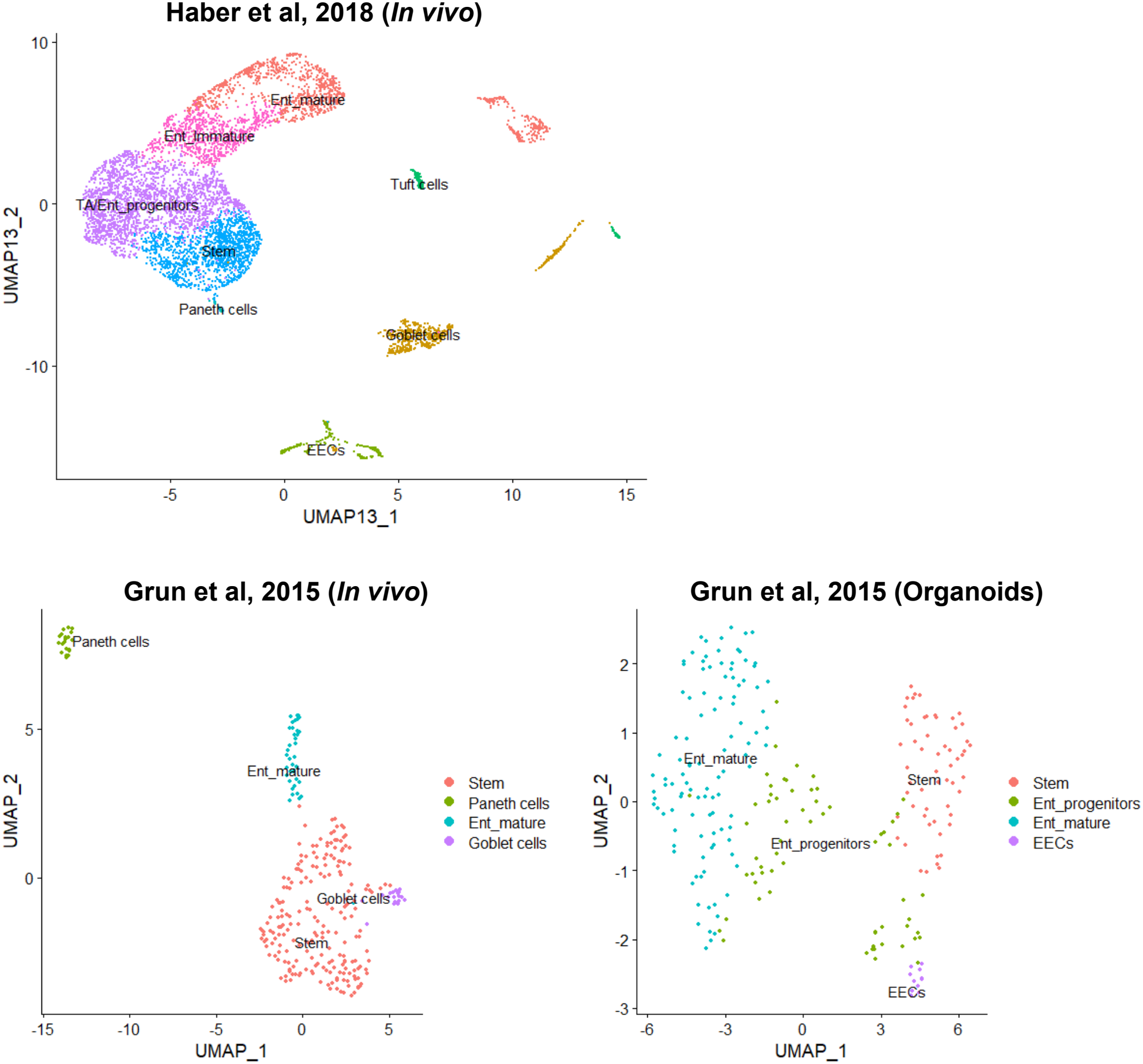
UMAP representations of scRNAseq datasets presented in Fig. 4A, showing clustering of cell types. TA= Transit Amplifying cells, Ent=Enterocytes, EECs=Enteroendocrine cells.

**Figure S5.**
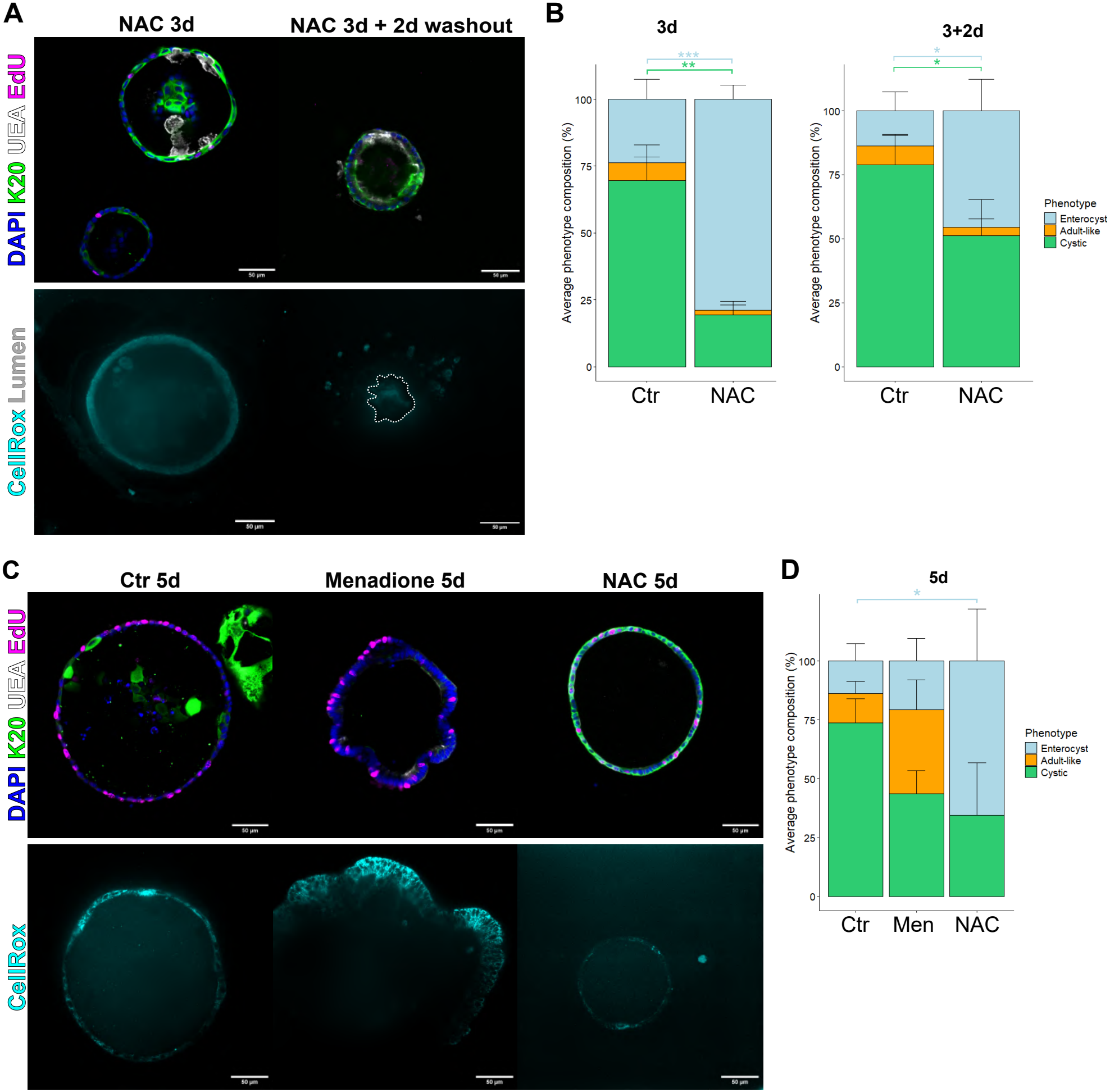
A. Immunofluorescence for adult cell identity markers (upper panel) and live imaging for CellRox (lower panel) post 5mM NAC treatment for 3d, followed or not by a 2d washout. Lumen autofluorescence is presented in grey pseudocolor. **B.** Quantification of the proportion of fetal organoids presenting the indicated phenotypes upon 3d of 5mM NAC treatment, followed or not by a 2d washout, versus control. PERMANOVA for global compositional differences, and beta-binomial models with Holm correction for phenotype–specific comparisons; * p-value<0.05, ** <0.01, *** <0.001, color-coded based on the phenotype considered. The control condition is illustrated in Fig.6B. **C.** Immunofluorescence for cell identity markers (upper panel) and live imaging for CellRox (lower panel) after 5d of 20μM menadione or 5mM NAC treatment, without washout. **D.** Quantification of the proportion of fetal organoids presenting the indicated phenotypes upon 5d of 20μM menadione or 5mM NAC treatment, without washout. PERMANOVA for global compositional differences, and beta-binomial models with Holm correction for phenotype–specific comparisons; * p-value<0.05, color-coded based on the phenotype considered.

